# Poor reproducibility of rodent gut microbiota response to dietary interventions across experiments in the same lab: a challenge for the field

**DOI:** 10.64898/2026.12.23.776508

**Authors:** Swang M. Shallangwa, Alan W. Walker, Alexander W. Ross, Peter J. Morgan

## Abstract

Lack of reproducibility has often been identified as a major drawback in gut microbiome research, including in rodent models. These inconsistencies can undermine confidence in the utility of these models in microbiome research. Therefore, a better understanding of the nature and causes of the variability in the gut microbiota across different rodent-based experiments is crucial to interpret results and mitigate inconsistencies.

Here, we conducted a retrospective combinatorial analysis of nutritional interventions in Sprague-Dawley rats supplied by Charles River for four separate studies, which were designed to be as similar and comparable as possible, to determine similarities or differences in their gut microbiota composition. In these studies, rats were fed either 10% w/w pectin or control diets of cellulose (5% w/w or 10% w/w). Our studies revealed significant differences in the response of the gut microbiota of rats across the separate experiments, with some bacteria (e.g., *Allobaculum fili, Bacteroides ovatus, Bacteroides caecimuris, and Bacteroides intestinalis*) being abundant responders in some studies but undetected in others. The observed divergence in microbial responses highlights the need for caution when generalising findings from individual microbiome experiments. We also examine potentially confounding factors that can cause rodents to be inconsistent and potentially misleading models to study microbiome-based responses to diet and other challenges.

## Introduction

The term “gut microbiota” refers to the community of microorganisms living within gastrointestinal tracts, which includes bacteria, archaea, eukaryotes and viruses (Turner, 2018). Of all the body sites in mammalian hosts, the gut tends to harbour the most abundant and complex microbiota, with thousands of distinct species identified, many of which remain unclassified and of undetermined functional significance (Almeida et al., 2019; Rosenberg, 2024).

The gut microbiota typically plays a key role in digestion and nutrient uptake, the synthesis of short-chain fatty acids, amino acids, and vitamins, the maintenance of intestinal mucosal integrity, and the development of the immune system (Sekirov et al., 2010; Kamada et al., 2013). Additionally, the gut microbiota can influence many other organ systems, such as the brain, lungs, skin, and liver, affecting their function and potentially contributing to the pathogenesis of several diseases (Kamada *et al*., 2013). The composition of the gut microbiota is influenced by several factors, including stochastic environmental exposures, host genetics, immunological factors, antibiotic usage and diet (Duncan et al., 2007; Flint et al., 2012; Hasan and Yang, 2019).

Since the introduction of high-throughput sequencing technologies, microbiota research has undergone rapid growth, providing novel insights and shedding new light on links between indigenous microbes and host health (Osman et al., 2018). Despite the remarkable progress, a considerable recurring issue has been a lack of reproducibility, including when applied to rodent-based studies, both between studies and between different labs (Hewitt et al., 2017). Poor reproducibility undermines scientific rigour and raises concerns about the relevance of rodent-based studies to human health research. While differences in phenotype between rodent models can be partly attributed to variations between animal microbiomes and cage effects, driven at least in part by coprophagy between co-housed animals (Stappenbeck and Virgin, 2016), a better understanding of the basis of the variation in microbiota composition between and across experiments is needed.

Here, we have performed a retrospective combinatorial analysis of four separate, but conceptually related, studies of the rat caecal microbiota in response to targeted dietary interventions, which were undertaken in our lab over a period of nine years. The aim was to examine the differences or similarities in the gut microbial composition between the different studies. While the protocols were not identical, they were nonetheless designed to be as similar as practically possible to enable comparison between studies. The studies compared rats whose diets were supplemented with either 10% (w/w) pectin or cellulose (5% or 10%), and the subsequent impacts on the gut microbiota of these animals. In Study 1 and Study 2 (Shallangwa et al., 2024), the original aim was to investigate links between dietary fibre-induced satiety and reducing body weight gain. Study 3 was set up to investigate the satiety-inducing effect of dietary fibre in diet-induced obese rodents (Adam et al., 2015), where rats were given similar experimental diets with pectin or control diets with cellulose. At the outset, Study 4 was designed to examine the effects of synthetic phenolic antioxidants on the gut microbiota when pectin was added to the diets, with the control diets containing cellulose (unpublished).

The combinatorial analysis of these four studies presented here demonstrates significant variation in microbiota composition across studies and indicates an inconsistent response to feeding with 10% (w/w) pectin between experiments. As many of the potential sources of variation between the individual studies are hard to control, this presents a particular challenge for rodent-based microbiome research and has important ramifications for studies using these models to relate microbiota composition to host function.

## Materials and Methods

### Diets

The diets used in Study 1 and Study 2 are as described in Shallangwa et al. (2024). In Study 1, the control diet was 5% w/w cellulose (CON_Study1), and the experimental diet was 10% w/w apple pectin obtained from Revital Ltd (PEC_Study1) (Supplementary Table S1). The diets in Study 2 were similar; the experimental diet was 10% w/w apple pectin obtained from Cambridge Commodities Ltd (PEC_Study2), while the control diet was 5% w/w cellulose (CON_Study2) (Supplementary Table S2).

The diet for Study 3 was as described previously (Adam et al., 2015). The rats fed the experimental diet containing pectin had cellulose replaced with 10% apple pectin (high-methoxyl, high-viscosity apple pectin; Solgar Apple Pectin, Revital Ltd., Ruislip, Middlesex, UK). The low-fat diet with 5% cellulose served as the control diet (CON_Study3), the high-fat diet with 10% w/w pectin was labelled as (HFPEC_Study3), while the low-fat diet with 10% w/w pectin was labelled as (LFPEC_Study3) (Supplementary Table S3).

For Study 4, as in Studies 1-3, the low-fat diet used was refined, based on the AIN-93 M Diet (American Society of Nutrition, Bethesda, MD, USA) for maintaining adult rats. It was manufactured and supplied by Research Diets, Inc., New Brunswick, NJ 08901, USA (Supplementary Table S4). Pectin was obtained from Sigma (Sigma-Aldrich, Gillingham, Dorset, UK), and the antioxidant mixture was Paradigmox White (Kemin, South Port, Merseyside, UK). Following arrival from Charles River, rats were placed on a low-fat diet containing 10% w/w cellulose for 1 week. They were weight-matched and randomly assigned to diet groups, then singly housed for acclimatisation while still on the low-fat diet containing 10% w/w cellulose. At 2 weeks, they were transferred to experimental diets of either low-fat 10% w/w cellulose (CON_Study4), high-fat 10% w/w pectin (HFP_Study4), or high-fat 10% w/w pectin plus antioxidant (HFPAO_Study4).

### Experimental animals, study design and sample collection

Animal experiments were conducted as described in Shallangwa et al. (2024). In Study 1 (Shallangwa et al., 2024), 20 young adult outbred male Sprague-Dawley rats were obtained from Charles River Laboratories (Tranent, East Lothian, UK) and housed singly in cages in rooms maintained at 21 ± 2°C and 55 ± 10% humidity. The bedding used for the cages was made of sawdust, with shredded paper for nesting and plastic tunnels. Water for hydration was available ad libitum, and the photoperiod consisted of a standard 12:12 light:dark cycle. Study 1 was carried out at the old Rowett Institute building in 2011, which was located in Bucksburn, Aberdeen, at that time. Microbiota analysis, which included faecal microbial DNA extraction and Polymerase Chain Reaction (PCR) amplifications of 16S rRNA gene amplicons (V1-V2 regions), was carried out at the Rowett Institute located in Foresterhill, Aberdeen in 2017. For Study 2, sixteen young adult male Sprague-Dawley rats were obtained from Charles River Laboratories (Tranent, East Lothian, UK) in 2017 and housed under conditions closely matched to those of Study 1. Faecal microbial DNA extraction and PCR amplifications were performed in the new Rowett Institute building in 2017, in Foresterhill, Aberdeen.

For Study 3, the rats were also bought from Charles River Laboratories (Tranent, East Lothian, UK) at 6 weeks of age and reared to 12 weeks of age on the high-fat diet with the target of making them obese. They were housed in plastic cages sized: width – 35 cm, length – 50 cm, height – 20 cm, in rooms maintained at 21 ± 2°C and 55 ± 10% humidity. The bedding was also sawdust with shredded paper for nesting and plastic tunnels. Water was provided ad libitum, and the lighting system was standard 12 hours of light and 12 hours of dark. As with Study 1, Study 3 was conducted at the Rowett Institute in 2013, when it was located in Bucksburn, Aberdeen. Subsequent analysis, including faecal microbial DNA extraction and PCR amplifications, was conducted at the new Rowett Institute building located in Foresterhill, Aberdeen in 2017.

For Study 4, as for the other studies, the rats were also bought from Charles River Laboratories (Tranent, East Lothian, UK) in 2020. They were singly housed in plastic cages in rooms maintained at 21 ± 2°C and 55 ± 10% humidity. The bedding was sawdust with shredded paper for nesting, with plastic tunnels. Water was provided ad libitum, and the lighting system was standard 12 hours of light and 12 hours of dark. Faecal microbial DNA extraction and PCR amplifications were performed in the new Rowett Institute building located at Foresterhill, Aberdeen in 2020.

In summary, the four studies were (i) Study 1 (Shallangwa et al., 2024), where the rats were purchased, and the study was conducted, in 2011, (ii) Study 2 (Shallangwa et al., 2024), where rats were purchased and the study was performed in 2017 (iii) Study 3, where the rats were purchased and work carried out in 2013, and (iv) Study 4, which used rats purchased in 2020.

### DNA extraction

Caecal contents from Study 1 (Shallangwa et al., 2024) and Study 3 were stored at −70°C for 6 years and 4 years, respectively, before microbial DNA extraction. Caecal contents from Study 2 (Shallangwa et al., 2024) and Study 4 were stored at −20°C, with microbial DNA extracted in the same year the rats were supplied. DNA was extracted using the FastDNA® SPIN Kit for Faeces (MP Biomedicals 116570200, MP Biomedicals SARL, Illkirch, France) and was processed according to the manufacturer’s instructions in all studies.

### PCR amplification of 16S rRNA genes and Illumina MiSeq sequencing

Rat caecal microbiota profiles were carried out using 16S rRNA gene amplicon sequencing (V1-V2 regions). This work was carried out as described in Shallangwa et al., (2024).

Although Studies 1-3 and Study 4 were analysed in different years, all DNA extraction, PCR amplification, sequencing and bioinformatic processing were conducted using the same protocols and analytical pipeline, to reduce the likelihood that methodological variation could be a major driver of between-study differences. The Centre for Genome-Enabled Biology and Medicine (CGEBM) of the University of Aberdeen conducted all of the Illumina MiSeq-based sequencing of 16S rRNA gene amplicons for all four studies. All FASTQ files are deposited in the NCBI database under project accession number PRJNA1468951.

### Statistical analysis and bioinformatics

Statistical analysis and bioinformatics were carried out as described in Shallangwa et al., (2024). In the current retrospective combinatorial analysis study, subsampling of 16S rRNA gene data was done at 3022 reads per sample to ensure consistency and an equitable basis for comparison. Illumina MiSeq-based sequencing datasets were analysed as described in Shallangwa et al., (2024) using the Mothur software package (Schloss et al., 2009), based primarily on the Mothur MiSeq standard operating procedure (Kozich et al., 2013). An OTU-based rather than ASV-based approach was chosen to reduce sensitivity to variations in minor, single base, sequence errors that might have occurred between different sequencing runs.

## RESULTS

### ILLUMINA MISEQ SEQUENCING OF V1-V2 REGIONS OF BACTERIAL 16S rRNA GENE AMPLICONS IN FOUR SIMILAR STUDIES REVEALS DIFFERENCES IN GUT MICROBIOTA COMPOSITION

To investigate potential variations in the gut microbiota response to dietary supplementation across the different studies, Sprague-Dawley rats supplied by the same vendor (Charles River Laboratories) over nine years were analysed. The sequenced data from the caecal microbiota of rats whose diets were supplemented with 10% (w/w) pectin from four studies, and their cellulose-fed control samples, were analysed using Mothur software (Schloss et al., 2009).

Initial analysis of alpha diversity revealed that across all studies, the cellulose-fed control groups exhibited higher observed operational taxonomic unit (OTU) richness and Chao estimated total OTU richness relative to their corresponding pectin-fed groups (Figure 1a, b). However, in contrast, analysis of observed richness between pectin groups revealed less overall consistency, and a significant difference in richness was observed between samples from the LFPEC_Study3 and the PEC_Study1 (P<0.001), HFP_Study4 (P<0.001) and HFPAO_Study4 (P<0.01) (Figure 1a). Analysis of Chao estimated total richness between pectin groups followed the same pattern as the observed OTU richness. Additionally, there was a significant difference between rats in the LFPEC_Study3 vs the PEC_Study2 (P<0.01) (Figure 1b). Therefore, the results showed that, overall, feeding with pectin diets led to a reduction in rat gut microbiota OTU richness compared to the control cellulose-fed groups. However, there were also statistically significant variations in microbiota richness following pectin feeding between different studies.

**Figure 1:**
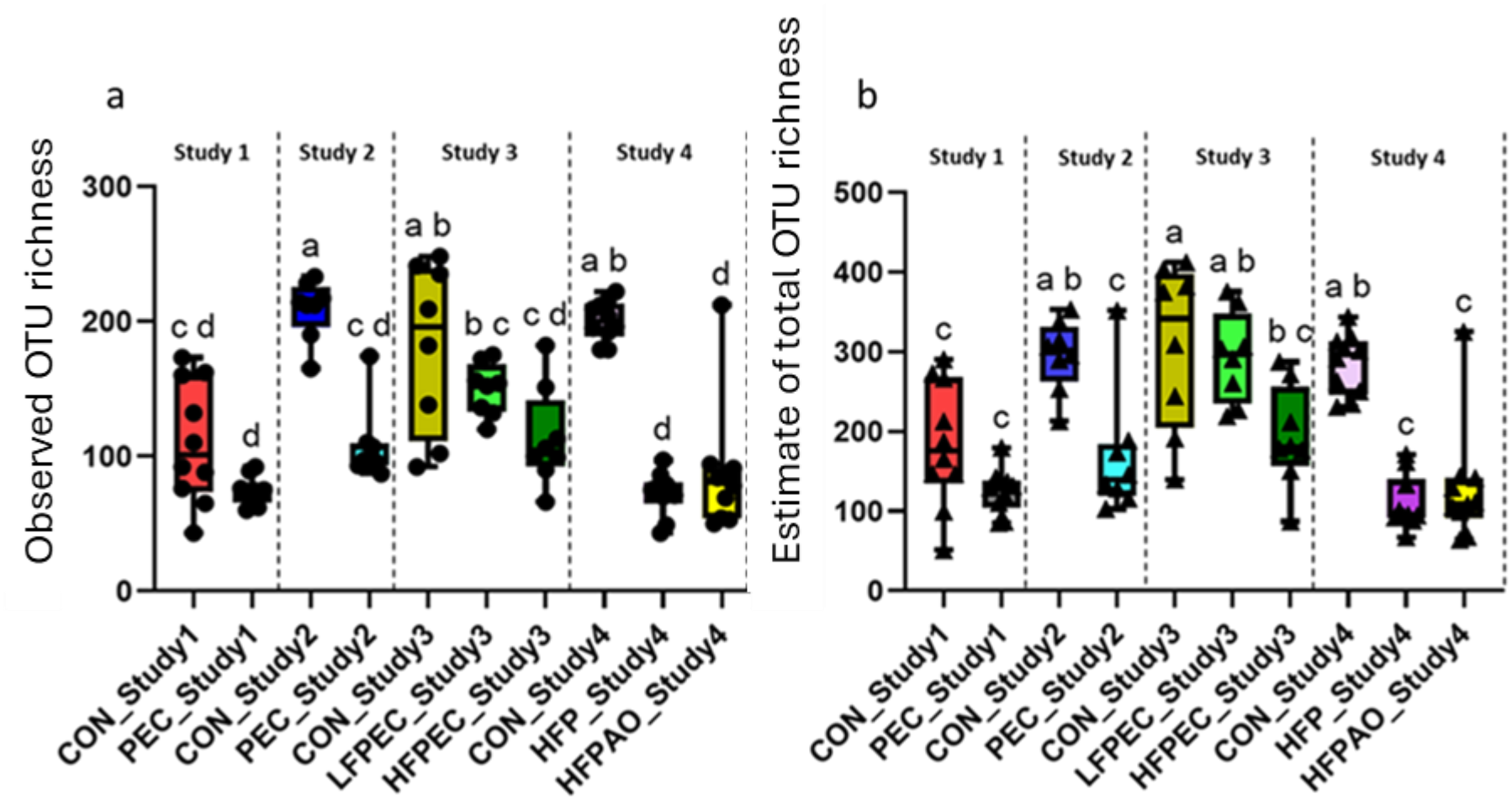
Alpha diversity showing differences in OTU richness across the four different studies. (a) Observed OTU richness (b) Chao-based estimate of total OTU richness in pectin groups and their cellulose controls. Data were analysed by one-way ANOVA with Tukey’s post hoc test. Within figures, values labelled with different letters are significantly different (P<0.05).

As the alpha diversity analyses indicated that there were significant differences between rats fed the control cellulose diet and the pectin diets, but also differences between different experiments fed pectin diets, we next investigated beta diversity, which demonstrates differences in microbiota composition between different groups, and was visualised using Bray-Curtis-based PCoA plots (Figure 2). Analysis of molecular variance (AMOVA, as implemented in the Mothur software package) revealed significant differences in clustering between experiments. Importantly, clear and distinct clustering of the caecal microbiota of the pectin groups was observed across different studies, despite all diets being supplemented with 10% w/w pectin, and these differences were highly significant (all P < 0.001) (Figure 2). Conversely, there was no difference in clustering between pectin groups within individual studies. For example, there was no difference in clustering between the pectin groups in Study 4, and likewise, no difference in clustering between the pectin groups in Study 3. The clustering of the caecal microbiota between the cellulose controls across the different studies was also significantly different (P<0.001).

**Figure 2:**
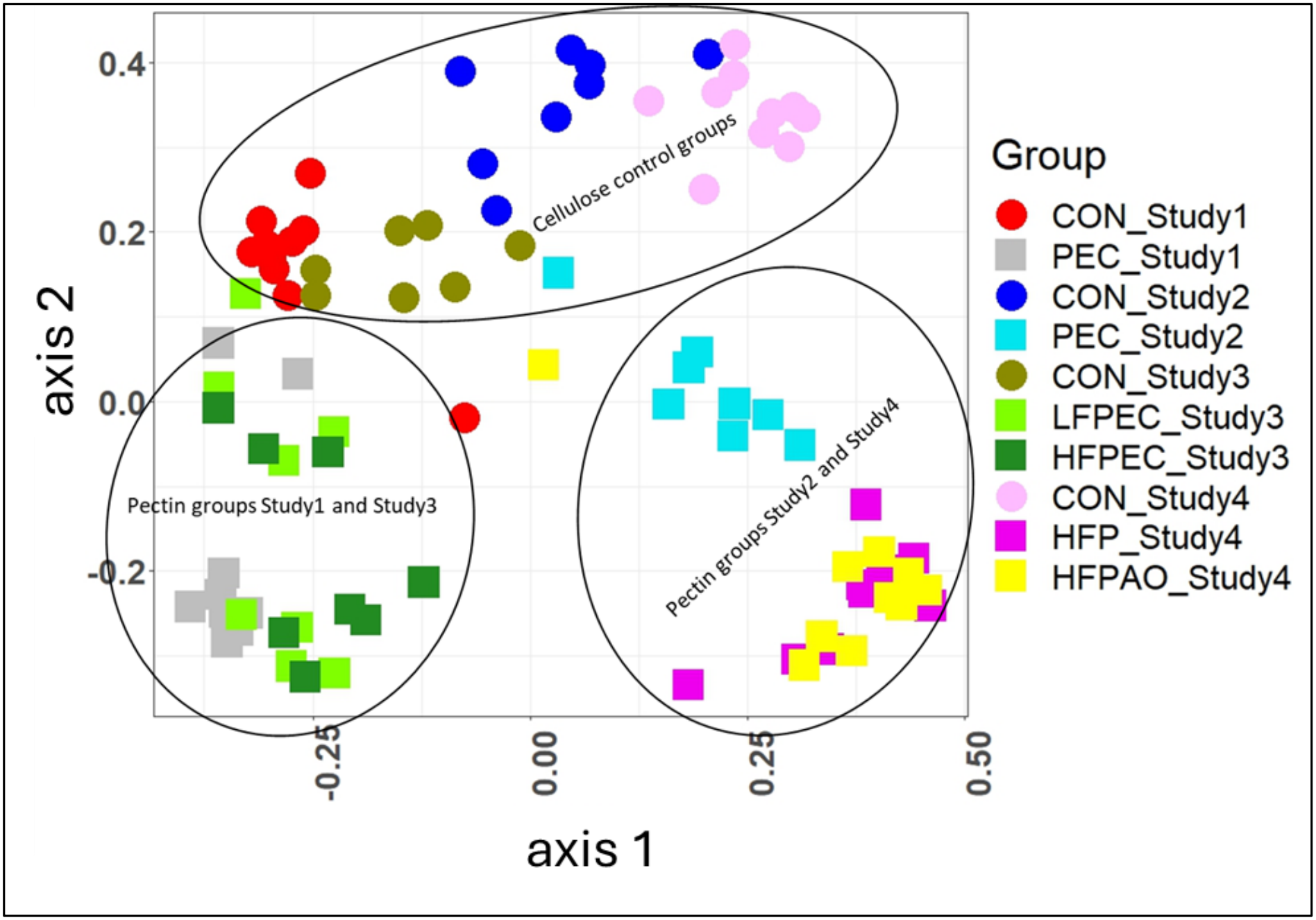
Beta diversity microbiota analysis, showing differences in clustering between the different studies and the diet groups. Bray Curtis-based PCoA of the caecal microbiota in pectin groups and their cellulose controls from Study 1 (CON_Study1 n=10, PEC_study1 n=10), Study 2 (CON_Study 2 n=8, PEC_Study2 n=8), Study 3 (CON_Study3 n=8, LFPEC_Study3 n=8, HFPEC_Study3 n=8) and Study 4 (CON_Study4 n=10, HFP_Study4 n=10, HFPAO_Study4 n=10).

The alpha and beta diversity measures shown above demonstrated clear statistically significant differences in rat gut microbiota between studies, even though the animals were fed similar core diets. Next, we investigated whether specific bacterial taxa were associated with these differences using the Metastats function as implemented in Mothur.

At the family level of classification, there were several large-scale and statistically significant differences between studies, even though animals were fed similar diets. For example, *Bacteroidaceae* was significantly proportionally higher in the pectin groups of Study 4 (HFP_Study4 and HFPAO_Study4) in comparison to the control CON_Study4 (both P<0.01) (Figure 3a). The same pattern was true for Study 2, where *Bacteroidaceae* was significantly proportionally higher in PEC_Study2 in comparison to CON_Study2 (P<0.05) (Figure 3a). Across the pectin groups, there was no significant difference in the proportional abundance of the family *Bacteroidaceae* between Study 4 and Study 2, but it was significantly proportionally lower in Study 1 and Study 3 compared to Study 4 or Study 2 (Figure 3a). The lowest proportional abundance of the family *Bacteroidaceae* across the pectin groups was recorded in PEC_Study1. The family *Lachnospiraceae* was significantly proportionally lower in PEC_Study1 in comparison to HFP_Study4 and PEC_Study2 (all P<0.01) (Figure 3b). The proportional abundance of the family *Erysipelotrichaceae* was significantly higher in PEC_Study1 compared with all the other groups (Figure 3c). Amongst the pectin groups, PEC_Study2 had the lowest proportional abundance of the family *Erysipelotrichaceae* (Figure 3c). The family *Peptostreptococcaceae* was significantly proportionally higher in CON_Study1 compared to all the other groups (Figure 3d). The proportional abundance of the family *Ruminococcaceae* was significantly higher in the cellulose control groups of each study in comparison to the pectin groups, except for Study 1 (Figure 3e). No significant difference in the proportional abundance of *Ruminococcaceae* was detected between the pectin groups (Figure 3e). The proportional abundance of *Clostridiaceae* was significantly higher in CON_Study1 compared to the other groups (Figure 3f).

**Figure 3:**
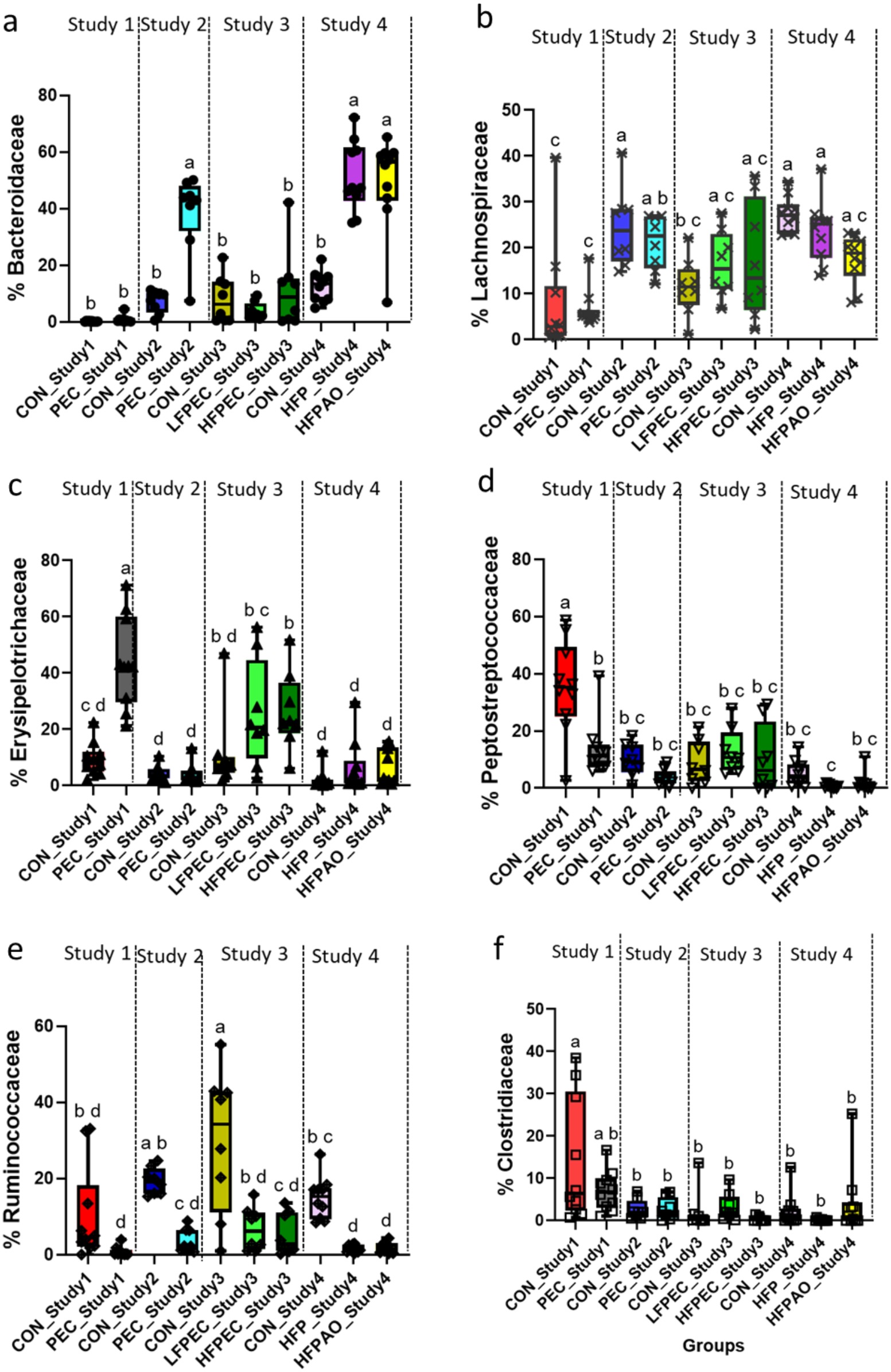
Box plot representing the percentage proportional abundance of the six most proportionally abundant families between different pectin groups and their cellulose controls. (a) *Bacteroidaceae* (b) *Lachnospiraceae* (c) *Erysipelotrichaceae* (d) *Peptostreptococcaceae* (e) *Ruminococcaceae* (f) *Clostridiaceae*. Statistical significance was determined by Metastats in Mothur and Benjamini-Hochberg correction. Within figures, values labelled with different letters are significantly different (P<0.05).

Analysis with Metastats at the OTU level also demonstrated huge variability between rats fed the similar diets across all four studies. Taking the eight most proportionally abundant OTUs as illustrative examples, the results showed that OTU1, identified as *Romboutsia ilealis*, was significantly proportionally higher in CON_Study1 compared with all other groups (Figure 4a). OTU2 *Allobaculum fili* from the family *Erysipelotrichaceae* was significantly proportionally higher in PEC_Study1 compared to CON_Study1 (P<0.01) (Figure 4b). However, it was not detected in Study 2 (Figure 4b). The proportional abundance of *Allobaculum fili* in Study 4 was higher in the pectin groups (HFP_Study4 and HFPAO_Study4) vs the control (CON_Study4), with the same pattern also observed in Study 3 (Figure 4b). Across the pectin groups, the proportional abundance of *Allobaculum fili* was significantly higher in Study 1 and Study 3 compared to Study 4, which were the studies that were conducted in 2011 and 2013, respectively (Figure 4b). The proportional abundance of OTU3, identified as *Bacteroides ovatus* from the family *Bacteroidaceae*, was significantly higher in the pectin groups of Study 4 compared to the other groups (Figure 4c). However, this OTU was not detected in Study 1 and Study 2 (Figure 4c). *Bacteroides intestinalis* (OTU4) was significantly proportionally higher in the pectin and control groups of Study 4 compared to the control and pectin groups in the other studies (Figure 4d), but was found to be absent in the other studies. OTU5 (*Bacteroides caecimuris*) was significantly proportionally higher in PEC_Study2 compared to CON_Study2 (P<0.05) (Figure 4e). In Study 4, OTU5 (*Bacteroides caecimuris*) was significantly proportionally higher in PEC_Study2 compared to its cellulose control group (Figure 4e). The proportional abundance of OTU6 (*Turicibacter sanguinis*) was significantly higher in PEC_Study1 compared to its control CON_Study1 (P<0.05) (Figure 4f). Between the pectin groups in the different studies, *Turicibacter sanguinis* was significantly proportionally higher in PEC_Study1 compared to the other pectin groups (Figure 4f). The proportional abundance of OTU7 (*Escherichia coli*) from the family *Enterobacteriaceae* was significantly higher in PEC_Study1 compared to CON_Study 1 (P<0.01) (Figure 4g). In study 3, it was significantly proportionally higher in the PEC_Study3 compared to CON_Study3 (P<0.05) (Figure 4g). Between the pectin groups in all of the studies, OTU7 (*Escherichia coli*) was higher in the pectin groups of Study 1 and Study 3 compared to Study 2 and Study 4 (Figure 4g). The proportional abundance of OTU8, identified as *Alistipes finegoldii* (92.31% similarity), from the family *Rikenellaceae,* was significantly proportionally higher in CON_Study4 in comparison to the other groups (Figure 4h). It was also significantly proportionally higher in CON_Study2 compared to CON_Study1 (P<0.01) and CON_Study3 (P<0.05) (Figure 4h). The proportional abundance of OTU8 was observed to be the lowest in Study 1 in comparison with the other studies (Figure 4h).

**Figure 4:**
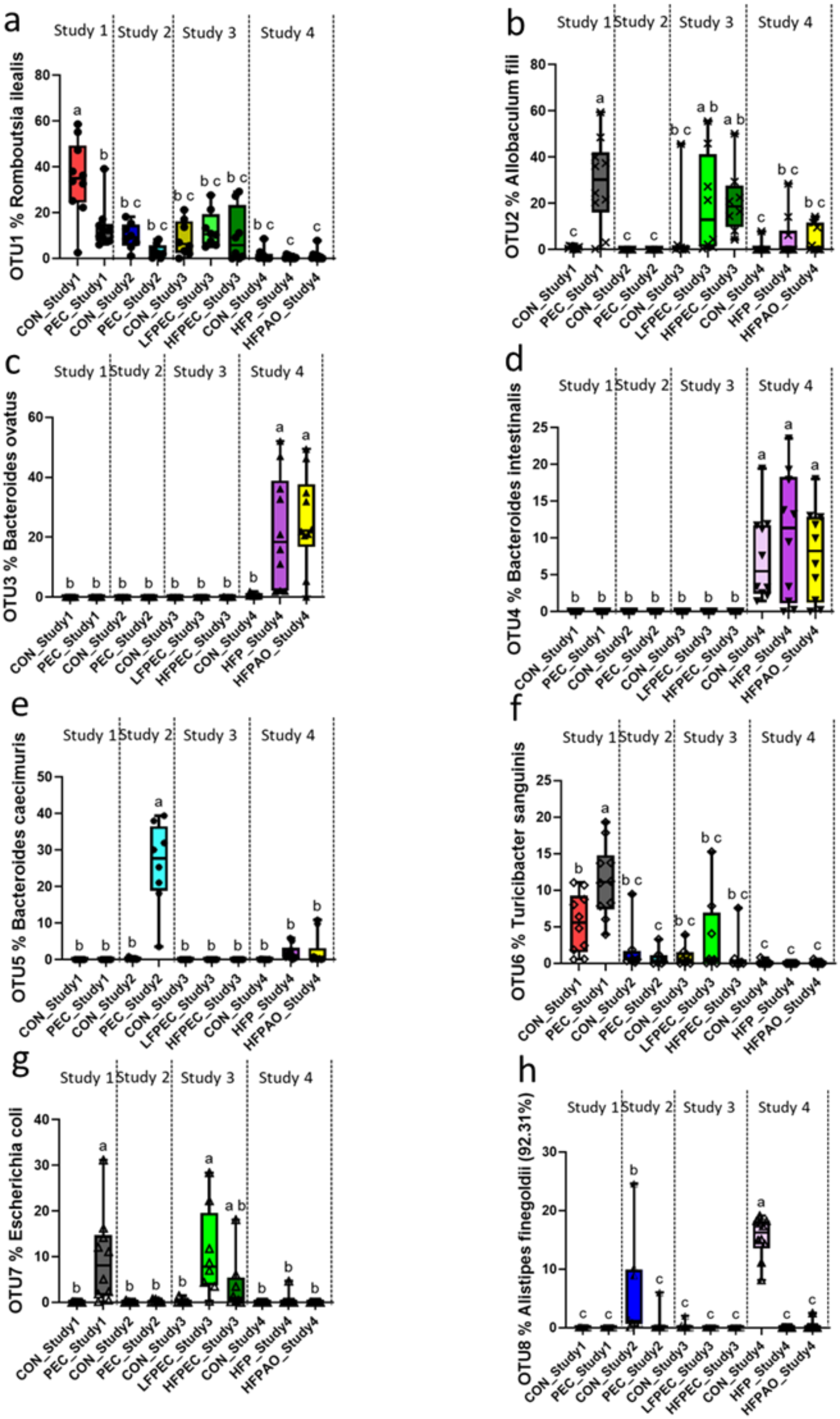
Box plot representing relative abundance of the eight most proportionally abundant OTUs between different pectin groups and their cellulose controls. (a) OTU1 *Romboutsia ilealis* (b) OTU2 *Allobaculum fili* (c) OTU3 *Bacteroides ovatus* (d) OTU4 *Bacteroides intestinalis* (e) OTU5 *Bacteroides caecimuris* (f) OTU6 *Turicibacter sanguinis* (g) OTU7 *Escherichia coli* (h) OTU8 *Alistipes finegoldii* (92.31% similarity).

Taken together, these results demonstrate that although the rats were obtained from the same vendor and the experiments were designed to be as similar as possible, the gut microbiota composition of rats in the different studies was profoundly different. This highlights poor reproducibility across experiments, and the potential inherent dangers of drawing firm conclusions from individual studies.

## DISCUSSION

This study aimed to investigate similarities and differences in gut microbiota composition between studies where rats were fed soluble fibre pectin or the control diet, cellulose. The overall results showed large inconsistencies in the bacterial taxa that were found to be associated with the dietary changes in each study. A key point to note is that highly significant microbiota variation was observed from the experimental outputs of just one laboratory over time, despite attempts to standardise conditions as far as practically possible. The conclusion that follows from this observation is that results generated between *different* laboratories, which will likely have even more sources of variation, are likely to show even worse reproducibility. In line with our findings, heterogeneity in rodent gut microbiota studies arising from various factors such as diets, housing conditions, stress factors and animal sources has been reported in multiple previous studies (Laukens et al., 2016; Arrieta et al., 2016; Franklin and Ericsson, 2017; Metwaly et al., 2025). The work presented here provides further evidence for confounding factors.

It is important to note that, although the core aim of each of our four studies was to examine the impact of pectin or cellulose-based diets on the rat caecal microbiota in replicate studies, some differences in experimental details were inevitable due to the year of the study, the availability of pectin and sample storage length. Each of these may have contributed to the highly divergent microbiota results observed. Table 1 below is a summary of the experimental details in the different studies, highlighting potential sources of variation and differences in the studies investigated.

**Table 1:** Potential sources of variation across the four included studies.

| Potential sources of variability in gut microbiota |  |  |  |  |
| Variables | Study 1 | Study 2 | Study 3 | Study 4 |
|---|---|---|---|---|
| Source of rats | Charles River<sup>1</sup> | Charles River<sup>1</sup> | Charles River<sup>1</sup> | Charles River<sup>1</sup> |
| Experiment year | 2011 | 2017 | 2013 | 2020 |
| Animal house | Rowett Institute old facility | Rowett Institute new facility | Rowett Institute old facility | Rowett Institute new facility |
| Analysis Year | 2017 | 2017 | 2017 | 2020 |
| Storage time and temp | 6 yrs; -70<sup>o</sup>C | Extracted and analysed the same year (2017), −20°C | 4 yrs; -70<sup>o</sup>C | Extracted and analysed the same year (2020), −20°C |
| Pectin | Revital Ltd | Cambridge Commodities Ltd | Revital Ltd | Sigma |

<sup>1</sup>Same vendor facility, Tranent, East Lothian, UK

As shown in Table 1, all rats from the four studies were obtained from the same vendor and supply facility; however, the experimental year, animal housing, analysis year, caecal sample storage conditions, and sources of pectin varied. Each of these factors may have contributed to the divergence in results.

Although all four pectin-fed groups were different from one another, the year the rats were supplied and the study conducted appeared to be most strongly linked to the caecal microbiota results. Specifically, it was clear from Figure 2 that pectin-fed microbiota profiles from Studies 1 and 3 clustered more closely together than those from Studies 2 and 4. Of note, samples from Study 1 and Study 3 were stored in -70°C freezers for a comparatively long time (6 years and 4 years, respectively) while samples from Studies 2 and 4 were only stored frozen for a very short time before commencement of microbial DNA extraction and analysis. It has been shown previously that storing gut microbiota samples for a long period in freezers can result in altered gut microbiota profiles, especially members of the phylum *Bacteroidota,* thereby decreasing the diversity in these samples (Bahl et al., 2012; Dorsaz et al., 2020). This might be the reason why there was a low abundance of the family *Bacteroidaceae* in Study 1 and Study 3 compared to Study 2 and Study 4. This finding also highlights the potential need for caution when comparing microbiota results from samples that have been kept in frozen storage for different lengths of time.

Additionally, some of the variations in gut microbiota composition might be attributed to rodent husbandry measures used in the animal house of the vendor across the nine years the experiments were conducted over (Franklin and Ericsson, 2017). For instance, the movement of animals from one facility to another in the same animal house, the use of drugs such as antibiotics for treatment, and rederivation (rendering animals free of some disease-causing pathogens) can result in significant alteration of the gut microbiota (Ma et al., 2012; Franklin and Ericsson, 2017).

Diet has also been identified to exert dramatic effects in modulating the gut microbiota of rodents (Turnbaugh et al., 2009). Most of the commercial diets used by animal vendors are closed formulas and are proprietary. These diets can be milled to achieve targeted levels for specific nutritional requirements, but the source of raw materials for the diets, such as grains and other ingredients, can vary from year to year (Barnard et al., 2009). This implies rodents used in studies that were conducted in different years might be fed the same diet with the same formula, but the origin of the ingredients used in milling the diets might come from different sources, which could influence the composition of the gut microbiota (Franklin and Ericsson, 2017). These variations in the baseline gut microbiota that might be responsive or resilient to dietary fibre changes make it difficult to determine how the gut microbiota will respond to dietary fibre interventions and whether the host will benefit from these changes (Healey et al., 2017). Many previous studies have demonstrated that the baseline gut microbiota and average long-term dietary fibre intake may influence gut microbiota and host response. However, a large number of dietary intervention studies to modulate the gut microbiota do not take into consideration the baseline gut microbiota (which is one of the limitations of this study) and habitual dietary fibre intake, which are key factors in understanding the link between the gut microbiota and host responsiveness to dietary fibre interventions (Healey et al., 2017).

Furthermore, a main source of the rodent pup gut microbiota is the birth dam, and this should not be overlooked when considering variations in the gut microbiota between studies (Franklin and Ericsson, 2017). In established colonies, the gut microbiota is considered to remain stable over generations (Chung et al., 2012). Nonetheless, if new dams are brought or introduced into a colony, they may have a gut microbiota that varies greatly from the gut microbiota of others in the colony (Franklin and Ericsson, 2017). While it is well established that the gut microbiota of rodent pups is influenced by the dam, the influence of a male brought in for mating, even if it is for a transient period, will also influence the gut microbiota of the litters through coprophagy of the sire’s faeces by the dam (Franklin and Ericsson, 2017).

Another possible source of variation in the clustering of the gut microbiota samples in the pectin groups is that the pectin was supplied by different manufacturers for the different studies, as it proved impossible to purchase the same type of pectin for all the studies from the same source (Table 1). Various studies have demonstrated that the degree of methyl esterification, the homogalacturonan-to-rhamnogalacturonan ratio and the molecular weight of pectins are dominant factors that can influence the gut microbiota (Larsen et al., 2019; Pascale et al., 2022). Although we only used high-methoxyl apple pectins for the four studies, the fact that they were sourced differently might have contributed to the difference in the gut microbiota composition.

Regardless of pectin source, some of the results, such as a high proportional abundance of family *Bacteroidaceae* in the pectin groups of rats in the study conducted in 2017 and 2020, agree with findings from other studies, where it was discovered that pectin promotes the abundance of members of the family *Bacteroidaceae,* as many species (such as *Bacteroides ovatus* and *Bacteroides intestinalis*) belonging to this taxa possess the enzymatic capacity to degrade pectin (Arumugam et al., 2011; Onumpai et al., 2011; Tian et al., 2017; Larsen et al., 2019; Elshahed et al., 2021; Pascale et al., 2022; Steigerwald et al., 2024). Our studies showed that OTU3, identified as *Bacteroides ovatus*, and OTU4, identified as *Bacteroides intestinalis*, were significantly more proportionally abundant in the caecal microbiota of the batch of rats in Study 4 following pectin feeding. However, they were not detected in the other three studies, further emphasising strong batch effects and poor reproducibility when using rodent models.

It was also found that the pectin-fed groups of rats in the study conducted in 2011 (Study 1) and 2013 (Study 3) had a significantly higher proportional abundance of members of the families belonging to the phylum *Bacillota* (*Firmicutes*), and a significantly lower proportional abundance of members of the families belonging to the phylum *Bacteroidota*, compared to those supplied in 2017 and 2020. This suggests that within the phylum *Bacillota,* pectin degraders may also be present. This is in agreement with studies of the human microbiota, which have shown that *Bacillota* species such as *Lachnospira eligens* and certain strains of *Faecalibacterium prausnitzii* can utilise pectin for growth (Lopez-Siles et al., 2012; Chung et al., 2016; Gómez et al., 2016). Further analysis at the OTU-level data revealed that the proportional abundance of an OTU identified as *Allobaculum fili,* belonging to the *Bacillota* family *Erysipelotrichaceae*, was particularly dominant in the caecal microbiota of rats whose diets were supplemented with pectin in Studies 1 and 3 (rats supplied in 2011 and 2013, respectively), but this OTU was not detected in all rats in Study 2 (supplied in 2017). This finding further highlights the potential impact of batch effects, or variations in baseline microbiota over extended periods at vendor facilities.

## CONCLUSIONS

Findings in this study demonstrate that the caecal microbiota of rats in the different studies conducted at different times show major variations in gut microbiota composition, despite efforts to maintain broadly comparable experimental conditions. Numerous factors, such as the type of feeding, the baseline gut microbiota, husbandry methods in the animal house, sample storage and the environment where the study was conducted, may play important roles in modulating the rodent gut microbiota. These factors made it challenging to replicate studies exactly within our own lab, and this problem would likely be even more challenging when trying to replicate studies between different labs. Given the obvious sensitivity of microbial composition to a variety of factors that are largely beyond the experimenters’ control, our results highlight that such extraneous factors can result in poor reproducibility over time. This means that results from individual rodent-based studies should be interpreted with caution, and may provide limited insight into the functional relationship between diet (and other stimuli) and the gut microbiota.

## ACKNOWLEDGMENTS

The authors thank Dr Clare Adam for providing the material for gut microbiota profile analysis from her original study (Adam et al., 2014), and Lynn Thomson, Karen Hislop and Freda Farquharson for their help with DNA extractions and 16S rRNA gene amplicon library preparation. They also thank the Centre for Genome-Enabled Biology and Medicine at the University of Aberdeen for generating the 16S rRNA gene amplicon sequencing data.

## AUTHORSHIP

SS, AW, AR and PM designed the study, SS carried out the study and analysed the data, SS, AW, AR and PM interpreted the findings, and SS, AW and PM wrote the article. All authors commented on the final version of the manuscript.

## DATA AVAILABILITY STATEMENT

All 16S rRNA gene sequence data have been deposited in the NCBI database under project accession number PRJNA1468951.

