## Supplementary table for "Poor reproducibility of rodent gut microbiota response to dietary interventions across experiments in the same lab: a challenge for the field"

**Supplementary Table S1**: Composition of experimental diets for Study 1[1].

Re-used from Adam *et al.*, (2014), under CC BY 3.0 licence.

| **Diet** | **CON_Study 1** | **PEC_Study 1** |
| --- | --- | --- |
| **Ingredients (% w/w)** | | |
| Maize starch | 41.57 | 41.57 |
| Maltodextrin | 15.5 | 15.5 |
| Sucrose | 10 | 10 |
| Casein | 14 | 14 |
| Soyabean oil | 4 | 4 |
| AIN-93 Mineral mix | 3.5 | 3.5 |
| AIN-93 Vitamin mix | 1 | 1 |
| Choline bitartrate | 0.25 | 0.25 |
| L-cystine | 0.18 | 0.18 |
| Cellulose | 5 | 0 |
| Pectin[2] | 0 | 10 |
| ME[3] (MJ/kg) | 15.2 | 15.2 |
| GE[4] (MJ/kg) | 17.4 | 17.1 |
| **Composition (% w/w)** | | |
| Dry matter | 92.2 | 92.2 |
| Total carbohydrate[5] | 58.5 | 57.5 |
| Total nitrogen[6] | 2.0 | 2.1 |
| Total fat[7] | 5.0 | 4.7 |
| NSP[8]- soluble | 0.46 | 4.23 |
| NSP[9] insoluble | 3.45 | 0.62 |

[1]Diets were based on AIN-93 M diet (American Society for Nutrition, Bethesda, MD USA) and manufactured by Special Diet Services Ltd. (Witham, Essex UK).

[2]Apple pectin (Solgar Apple Pectin; Revital Ltd.).

[3]ME, metabolisable energy calculated from Atwater Fuel Energy of diet components.

[4]GE, gross energy determined using Gallenkamp Adiabatic Bomb Calorimeter.

[5]Total carbohydrate by standard acid-hydrolysis followed by colorimetric glucose determination.

[6]Total nitrogen determined using VarioMax CN Analyser.

[7]Total fat measured using standard acid-hydrolysis and gas chromatography

[8]NSP, non-starch polysaccharides, analysed by the Englyst procedure [27],

using gas chromatography and spectrophotometry to measure constituent sugars

**Supplementary Table S2**: Composition of experimental diets, Study 2[1].

| **Diet** | **CON_Study 2** | **PEC_Study 2** |
| --- | --- | --- |
| **Ingredients (% w/w)** | | |
| Maize Starch | 46.57 | 41.57 |
| Maltodextrin | 15.5 | 15.5 |
| Sucrose | 10 | 10 |
| Casein | 14 | 14 |
| Soyabean Oil | 4 | 4 |
| AIN93 Mineral mix | 3.5 | 3.5 |
| AIN93 Vitamin mix | 1 | 1 |
| Choline bitartrate | 0.25 | 0.25 |
| L-cystine | 0.18 | 0.18 |
| Cellulose | 5 | 0 |
| [2]Pectin | 0 | 10 |

[1]Diets were based on AIN-93 M diet (American Society for Nutrition, Bethesda, MD USA) and manufactured by Special Diet Services Ltd. (Witham, Essex, UK).

[2]Apple pectin (Cambridge Commodities Ltd., Ely, Cambridgeshire, England)

**Supplementary Table S3**: Composition of experimental diets, Study 3.

Re-used from Adam, Thomson, et al., (2015) under CC BY 3.0 licence

| | **Diets** | | |
|---|---:|---:|---:|
| **Ingredient** | **CON_Study3**[1] | **LFPEC_Study3** | **HFPEC_Study3** |
| Lard[2] | 0 | 0 | 19.4 |
| Rice starch | 0 | 0 | 22.8 |
| Maize starch | 46.6 | 41.6 | 0 |
| Maltodextrin | 15.5 | 15.5 | 0 |
| Sucrose | 10 | 10 | 10.5 |
| Casein | 14 | 14 | 26.7 |
| Soyabean oil | 4 | 4 | 4.3 |
| AIN-93 Mineral mix | 3.5 | 3.5 | 4.3 |
| AIN-93 Vitamin mix | 1 | 1 | 1.2 |
| Choline bitartrate | 0.25 | 0.25 | 0.3 |
| L-cystine | 0.18 | 0.18 | 0.4 |
| Cellulose | 5 | 0 | 0 |
| Pectin[3] | 0 | 10 | 10 |
| Energy (kJ/g)[4] | 15.9 | 15.9 | 18.8 |

[1] AIN-93M diet (American Society for Nutrition, Bethesda, MD, USA).

[2] Lard contains 0.97 mg/g cholesterol.

[3] Apple pectin (100% purity, high methoxyl, degree of esterification >50%; Solgar Apple Pectin; Revital Ltd., Ruislip, Middlesex, UK).

[4] Based on standard energy values of 16.7, 16.7, 37.7 and 8.4 kJ/g respectively for protein, carbohydrate, fat and fibre.

Diets manufactured and supplied by Special Diet Services Ltd, Witham, Essex, UK.

**Supplementary Table S4**: Composition of diet for in vivo antioxidant study, Study 4

| | **CON_Study 4** | | **HFP_Study 4** | | **HFPAO_Study 4** | |
|---|---|---|---|---|---|---|
| **Product #** | **D20091001** | | **D20031602** | | **D20031603** | |
| % | gm | kcal | gm | kcal | gm | kcal |
| Protein | 18 | 20 | 24 | 20 | 24 | 20 |
| Carbohydrate | 64 | 70 | 36 | 30 | 36 | 30 |
| Fat | 4 | 10 | 24 | 45 | 24 | 45 |
| Total | | 100 | | 95 | | 95 |
| Kcal/gm | 3.6 | | 4.7 | | 4.7 | |
| **Ingredient** | **gm** | **kcal** | **gm** | **kcal** | **gm** | **kcal** |
| Casein | 200 | 800 | 200 | 800 | 200 | 800 |
| L-Cystine | 3 | 12 | 3 | 12 | 3 | 12 |
| Corn starch | 452.2 | 1809 | 25.5 | 102 | 25.5 | 102 |
| Maltodextrin 10 | 75 | 300 | 100 | 400 | 100 | 400 |
| Sucrose | 172.8 | 691 | 172.8 | 691 | 172.8 | 691 |
| Cellulose, BW200 | 112 | 0 | 0 | 0 | 0 | 0 |
| Soya bean oil | 25 | 225 | 25 | 225 | 25 | 225 |
| Lard | 20 | 180 | 177.5 | 1598 | 177.5 | 1598 |
| Mineral mix S10026 | 10 | 0 | 10 | 0 | 10 | 0 |
| DiCalcium Phosphate | 13 | 0 | 13 | 0 | 13 | 0 |
| Calcium Carbonate | 5.5 | 0 | 5.5 | 0 | 5.5 | 0 |
| Potassium Citrate, 1 $H_20$ | 16.5 | 0 | 16.5 | 0 | 16.5 | 0 |
| Vitamin mix V10001 | 10 | 40 | 10 | 40 | 10 | 40 |
| Choline Bitartrate | 2 | 0 | 2 | 0 | 2 | 0 |
| Antioxidant mixture | 0 | 0 | 0 | 0 | 0.021 | 0 |
| Pectin (Sigma-Aldrich* 93854, 90% pure) | 0 | 0 | 95 | 190 | 95 | 190 |
| FD&C Yellow Dye #5 | 0.04 | 0 | 0 | 0 | 0.025 | 0 |
| FD&C Yellow Dye #40 | 0.01 | 0 | 0 | 0 | 0 | 0 |
| FD&C Yellow Dye #1 | 0 | 0 | 0.05 | 0 | 0.025 | 0 |
| **Total** | **1117.05** | **4057** | **855.85** | **4058** | **855.871** | **4058** |

| | | | | | |
|---|---|---|---|---|---|
| **Antioxidant mixture1 (%)** | **0.00** | | **0.00** | | **0.0025** |
| **Pectin2 (%)** | **0.00** | | **9.99** | | **9.99** |
| **Cellulose (%)** | **10.03** | | **0.00** | | **0.00** |
| **Fibre (%)** | **10.03** | | **9.99** | | **9.99** |

[1]Antioxidant mixture is Paradigmox white (Kemin, South Port, Merseyside, UK) containing Butylated hydroxytoluene (BHT), propyl gallate (PG), silicic and citric acid.

[2] Apple pectin Sigma-Aldrich, Gillingham, Dorset, UK
